# Exploration and development of a solvation-aware paradigm for molecular docking with HydratedDock

**DOI:** 10.64898/2026.12.10.772941

**Authors:** Xujun Zhang, Yiyang Shen, Saibin Yang, Jiale Zheng, Shi Li, Zichang Jin, Shukai Gu, Peichen Pan, Jike Wang, Mengcen Wang, Chao Shen, Tingjun Hou

## Abstract

Water molecules mediate protein-ligand recognition, yet most deep learning docking models predict ligand poses without jointly modeling surrounding hydration sites. Recent efforts to incorporate water into co-folding models have reduced overall folding performance. Here, we investigate three challenges in hydrated docking: constructing high-quality, consistent protein-ligand-water datasets, initializing the same number of candidate water molecules during training and inference, and assigning distinct representations to individual water sites. We generate hydration datasets using a standardized WaterMap protocol and represent local waters as optional, side-chain-like components of protein residues. Training and inference both initialize six ordered water slots per eligible residue, anchored at its Cα atom, with slot-specific occupancies and coordinate offsets encoded by an equivariant network. Comparisons of explicit water nodes and implicit water states guide the development of HydratedDock, a generative model for joint ligand-pose and hydration-site prediction within a fixed protein pocket. With 40 candidates per complex, HydratedDock achieves Top-1 success rates of 85.1% for pose accuracy and 84.1% for combined pose accuracy and physical validity on PoseBusters, compared with 81.2% and 79.2% for SigmaDock. Improvements extend to Astex and Runs N’ Poses. For hydration-site prediction, HydratedDock achieves an averaged F1 score of 48.70% compared with 34.76% for SuperWater. For virtual screening, with RTMScore rescoring, HydratedDock ranks first on more targets in the Demanding Evaluation Kits for Objective In Silico Screening (DEKOIS) 2.0 benchmark than SigmaDock. It also achieves the highest Boltzmann-enhanced discrimination of receiver operating characteristic (BEDROC) score among the tested workflows on a compound library experimentally screened against leukocyte receptor tyrosine kinase (LTK).

## Introduction

Molecular docking supports structure-based drug discovery by predicting protein-ligand binding poses and prioritizing compounds for experimental testing.^1^ Conventional docking programs combine conformational search with scoring functions that approximate the energetics of binding. Heuristic searches and simplified energy terms make large-scale virtual screening feasible, but can miss favorable poses or misrank compounds. Protein-ligand binding also reorganizes the surrounding solvent: waters can bridge polar groups, be displaced from a pocket, or form a local hydrogen-bond network around the bound ligand.^2^ However, detailed theoretical treatment of solvent effects is computationally demanding, limiting its use in large-scale virtual screening. Most molecular docking algorithms therefore neglect or simplify solvent effects, for example by omitting explicit water molecules or fixing their coordinates. These approximations enable fast calculations but offer limited gains in docking accuracy.^3^ Accurately accounting for solvent effects remains a major challenge in molecular docking.

Deep learning has introduced several approaches to enhence molecular docking. EquiBind, KarmaDock and FlexPose use geometric neural networks to predict coordinate changes; ^4,5,6^ TankBind and CarsiDock predict intermolecular distance relationships and reconstruct poses through geometric optimization;^7,8^ and DiffDock, SigmaDock and DynamicBind use generative models to sample molecular motion.^9,10,11^ These approaches differ in how they constrain ligand geometry and represent receptor flexibility. Flexible docking methods like FlexPose and DynamicBind update the protein as well as the ligand, whereas semi-flexible docking methods condition ligand generation on a fixed protein structure. Co-folding extends this task to joint structure prediction from protein sequences and ligand chemical descriptions. Umol predicts protein-ligand complexes from sequence information,^12^ and RoseTTAFold All-Atom and AlphaFold 3 extend joint prediction across several biomolecular modalities.^13,14^ Nevertheless Structure-conditioned docking remains useful when the receptor and binding pocket are already available and many compounds must be evaluated against the same target.

However, despite substantially improving protein-ligand pose prediction, the docking and co-folding models discussed above, including AlphaFold 3, do not explicitly model water molecules and their interactions with the binding partners. To our knowledge, no hydrated docking model based on artificial intelligence (AI) has yet been reported, although AI-based hydration-site prediction has made considerable progress. Methods based on convolutional neural networks (CNNs), such as HydraProt, identify water-containing regions on three-dimensional grids and refine them into discrete sites.^15^ Equivariant graph neural network (GNN) models enable direct coordinate prediction without a fixed spatial grid while preserving rotational equivariance. ^16^ This representation supports a generative workflow in which candidate water coordinates are sampled, scored and clustered into hydration sites. The number of candidate waters initialized at inference is also an important design choice that can substantially affect predictive performance. ^16,17,19^ SuperWater implements this workflow by initializing candidate waters around a protein, generating their coordinates with a diffusion model, and applying confidence scoring and clustering to obtain discrete sites.^17^ WaterFlow further develops this approach through flow matching and incorporates crystallographic symmetry mates to account for water-coordinating contacts across the crystal lattice.^18^ Despite these methodological advances, water generation remains conditioned on a fixed molecular structure and is not coupled to the evolving ligand pose during docking.

Recent co-folding models have begun to address joint biomolecule-water generation. BoltzW fine-tunes the structure module of Boltz-2 and uses structured-water selection, permutation-invariant optimal-transport objectives and surplus water tokens placed at degenerate positions to handle an unknown water count.^20^ However, BoltzW does not consistently improve overall structural accuracy: compared with Boltz-2, overall root-mean-square deviation (RMSD) improves on the Easy and Local subsets but worsens on the Global subset, and some interaction-specific local distance difference test (lDDT) scores also decrease. OpenFold3-P2-ft-water instead fine-tunes OpenFold3-P2 on binding-site waters and uses Hungarian assignment to account for their indistinguishability.^21^ This model improves water placement over its base model, but its reported ligand-pose success rates decrease after water fine-tuning, and the number of waters must still be specified at inference. In summary, incorporating water has not yielded consistent gains in overall structural accuracy in BoltzW and has reduced protein and ligand-pose accuracy in OpenFold3-P2-ft-water.

We suggest that three factors may contribute to these outcomes. (1) Crystallographic water labels have variable quality and incomplete coverage. Water records vary with resolution, local disorder and refinement practice, and some high-resolution structures contain no modeled waters.^22^ Such inconsistencies introduce noisy or missing training targets and can hinder learning. (2) Uncertain water counts complicate initialization. During diffusion-model training, water coordinates can be initialized by adding noise to reference water positions, but the number of waters is unknown at inference. Defining the candidate set directly from reference waters during training can therefore create a mismatch between training and inference that compromises prediction. (3) Water representation and target matching remain challenging. Unlike proteins and ligands, individual water molecules have no distinctive sequence or covalent connectivity that assigns them a persistent identity. Their representation must express local occupancy and geometry while allowing predictions to be matched consistently to training targets.

In this study, we focus on molecular docking because its lower development cost and shorter iteration cycle, compared with co-folding, allow us to build and refine a prototype within our computational resources. We develop HydratedDock, an AI-based hydrated docking model that coordinates protein-ligand-solvent interactions through an implicit representation of local water states. HydratedDock extends SigmaDock by incorporating water into molecular representations and interaction learning. The protein conformation remains fixed, the ligand is divided into rigid fragments at rotatable bonds, and water molecules are attached to protein Cα atoms as optional, side-chain-like components (Figure 2a). The architecture has three functional components: encoders that extract protein, ligand and water features, a shared interaction module that learns their interactions, and decoders that jointly predict ligand binding poses and hydration sites (Figure 2b).

Our contributions are as follows. (1) We construct a high-quality protein-ligand-water dataset based on PDBbind, Astex and PoseBusters using a standardized physics-based protocol with Schrödinger’s WaterMap, providing reliable and consistently defined reference hydration sites.^23,24^ (2) Inspired by La-Proteina,^25^ we treat local waters as optional side-chain-like components of protein residues. Each eligible residue carries six ordered water slots anchored at its Cα atom, so the number of candidate waters is initialized consistently during training and inference. (3) We explore explicit and implicit water representations for joint protein–ligand–water modeling. The selected equivariant representation uses water coordinates as its main geometric features and combines each ordered water-slot state with the corresponding protein-anchor features to distinguish individual water candidates. (4) We introduce a hydration-site aggregation strategy that integrates initial joint predictions, candidate screening, coordinate refinement, density pooling, spatial deduplication, and energy and geometry filtering to improve hydration-site prediction.

We assess HydratedDock’s performance in molecular docking, hydration-site prediction and virtual screening. For docking, we evaluate HydratedDock on PoseBusters, Astex and Runs N’ Poses. HydratedDock outperforms SigmaDock on all three datasets and several other docking methods in the benchmark comparisons. With 40 candidates per complex, Top-1 success on PoseBusters reaches 85.1% for pose accuracy and 84.1% when physical validity is also required, compared with 81.2% and 79.2% for SigmaDock, respectively. For hydration-site prediction, pooling 40 independent HydratedDock samples yields an average F1 score of 48.70% on PoseBusters at a 1 Å matching radius, compared with 34.76% for the 40-sample SuperWater oracle. For virtual screening, HydratedDock with RTMScore rescoring ranks first on 26 of 81 DEKOIS 2.0 targets, compared with 18 for SigmaDock with the same scoring function, while their average BEDROC values are similar. These results show that incorporating solvent effects can improve docking accuracy and hydration-site recovery, with a modest benefit for virtual-screening enrichment across targets.

## Results and Discussion

### Exploring joint modeling of proteins, ligands and water

As discussed above, hydrated docking presents three interrelated challenges: constructing a high-quality protein-ligand-water dataset with reliable and consistently defined reference waters; initializing candidate waters when their number and positions are unknown at inference; and representing water molecules to jointly model protein-ligand-water interactions within a docking network. We investigated these questions through the analyses described below.

#### Constructing high-quality protein-ligand-water datasets with WaterMap

We processed PDBbind2020,^26^ PoseBusters^27^ and Astex^28^ using a standardized structure-preparation and WaterMap workflow to generate PDBbind-WM, PoseBusters-WM and Astex-WM. Both the protein and bound ligand were retained during hydration sampling, so the reference sites capture the local hydration environment of each complex. To assess label coverage, we counted crystallographic waters and WaterMap sites within 10 Å of ligand heavy atoms in a common coordinate frame (Figure 1a). Across 19,434 paired PDBbind complexes, the median counts were 21 crystallographic waters and 91 WaterMap sites. The corresponding medians were 30 and 75 for the 308 PoseBusters complexes and 27 and 70 for the 85 Astex complexes. In PDBbind, 7.58% of complexes contained no crystallographic waters within this region, whereas WaterMap identified hydration sites. The standardized protocol thus provides consistently defined hydration targets across complexes with substantially different crystallographic water coverage.

**Figure 1.**
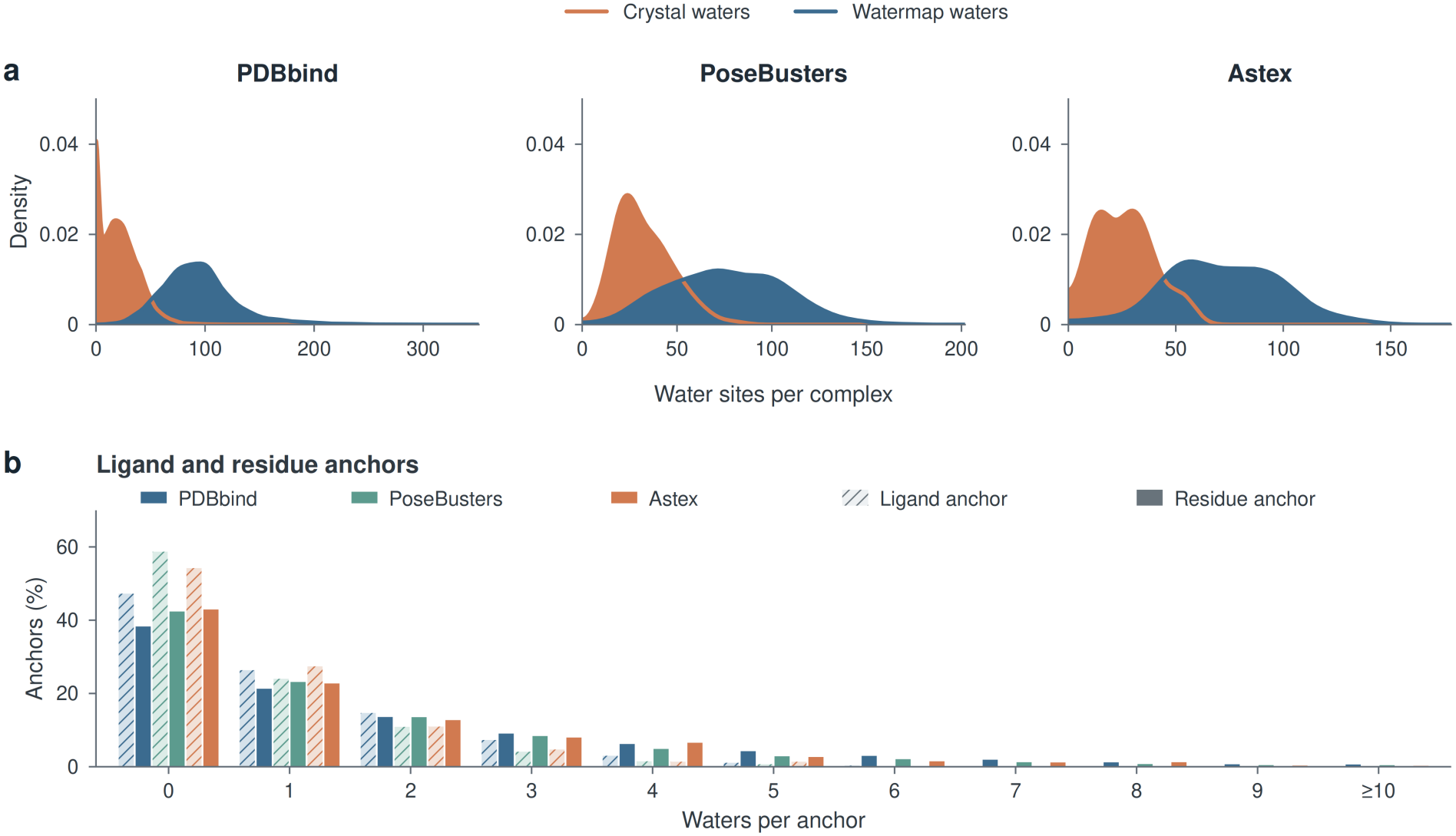
Distribusions of overall Hydration-site and Hyration-site per carrier. (a) Numbers of crystallographic waters and WaterMap sites within 10 Å of ligand heavy atoms in PDBbind, PoseBusters and Astex. Nine of 19,443 PDBbind candidates were excluded because ligand parsing failed. (b) Distributions of WaterMap sites per ligand polar-atom anchor and per residue anchor in 19,404 PDBbind, 308 PoseBusters and 85 Astex complexes. Water assignment is performed independently for the two anchor types, using the nearest ligand or protein polar atom within 3.8 Å; residue anchors aggregate assignments over complete residues in the 5 Å ligand pocket. Colors indicate datasets; hatched and solid bars denote ligand and residue anchors, respectively. Percentages are normalized within each dataset and anchor type. Counts of ten or more waters are grouped.

#### Initializing candidate waters with side-chain-like slots

A diffusion model can perturb reference water coordinates during training, but neither the number nor the positions of these waters is known at inference. We therefore sought to define the candidate-water space from the known protein and ligand structures alone, avoiding changes in initialization rules that could reduce prediction accuracy at inference. The atomistic representation of RoseTTAFold3 and the latent representation of La-Proteina inspired us to treat waters as optional, side-chain-like components of protein or ligand carriers.^25,29^ Each carrier receives a fixed number of slots, each storing an occupancy state and an oxygen coordinate relative to the carrier. Using the same carrier definitions and slot counts during training and inference keeps the candidate-water space consistent across both stages.

#### Exploring explicit and implicit water representations

Molecular dynamics simulations can account for solvent effects using explicit water molecules or implicit solvent models. Inspired by this distinction, as well as the atomistic representation of RoseTTAFold3 and the latent representation of La-Proteina, we explored explicit and implicit water representations for AI-based hydrated docking. We first explored an explicit representation in which each candidate water oxygen was represented as a graph node connected to neighboring protein and ligand atoms. Occupied slots were supervised using reference water coordinates, whereas empty slots were assigned the carrier coordinate and an occupancy label of zero. The graph neighborhood of each water was updated as its coordinates changed. In the initial configuration, one water slot was attached to each ligand polar atom. On the 308-complex PoseBusters set (PB308), with ten candidates sampled per complex, the joint oracle success rate for pose accuracy and PoseBusters validity decreased from 76.3% for water-free SigmaDock to 57.0%, while RMSD-only oracle success decreased from 87.7% to 72.3% (Table 1, row 1 and 2). Because the ligand pose evolves during docking, ligand-anchored waters are coupled to an uncertain carrier, which may account for the loss of docking accuracy.

**Table 1.** Water representations and docking performance on PB308.

| **ID** | **Water model** | **Water representation** | **Carrier** | **Slots** | **Water nodes** | **VAE dim.** | **RMSD success (%)** | **Joint success (%)** |
|---|---|---|---|---|---|---|---|---|
| 1 | None | Water-free SigmaDock | None | 0 | No | None | 87.7 | 76.3 |
| 2 | Explicit | Water nodes | Ligand polar atom | 1 | Yes | None | 72.3 | 57.0 |
| 3 | Explicit | Water nodes | Residue Cα | 1 | Yes | None | 87.0 | 82.1 |
| 4 | Explicit | Water nodes | Residue Cα | 3 | Yes | None | 85.4 | 78.2 |
| 5 | Implicit | VAE-based latent vector | Ligand polar atom | 5 | No | 16 | 85.06 | 77.27 |
| 6 | Implicit | VAE-based latent vector | Ligand polar atom | 5 | No | 4 | 86.36 | 77.27 |
| 7 | Implicit | Occupancy and offset | Ligand polar atom | 3 | No | None | 87.01 | 80.2 |
| 8 | Implicit | Occupancy and offset | Residue Cα | 3 | No | None | 88.31 | 81.2 |
| 9 | Implicit | Occupancy and offset | Residue Cα | 6 | No | None | 89.61 | 83.77 |

Row 9 is HydratedDock. All configurations use ten candidates per complex. RMSD success requires at least one candidate to satisfy the pose criterion; joint success requires that same candidate to pass PoseBusters checks. Row 7 uses RMSD < 2 Å and the remaining configurations use RMSD ≤ 2 Å. All rates are candidate-pool oracle metrics. Models with direct embedding of water occupancies and coordinate offsets use weights after 512 epochs (epoch index 511) and outer seed 0.

We next anchored the explicit water nodes to protein Cα atoms. With one slot per residue, joint oracle success reached 82.1%, exceeding the water-free baseline by 5.8 percentage points, while RMSD-only oracle success was 87.0% (Table 1, row 1 and 3). The improvement was therefore in the recovery of poses that were both accurate and physically valid. Increasing the capacity to three water slots per residue yielded RMSD-only and joint oracle success rates of 85.4% and 78.2%, respectively. The additional nodes and their associated edges enlarged the graph without improving docking performance over the one-slot model. These results motivated us to encode water slots within existing molecular features.

We next explored implicit water representations. Inspired by La-Proteina, we first evaluated latent diffusion for hydrated docking, using a variational autoencoder (VAE) to encode up to five waters around each ligand polar atom. The VAE compressed water occupancies and coordinates into a 16-dimensional latent vector, which was then generated jointly with the ligand pose. This model achieved 85.06% RMSD-only oracle success and 77.27% joint oracle success, compared with 87.7% and 76.3%, respectively, for the water-free baseline (Table 1, row 1 and 5). Its joint success exceeded the baseline by 0.97 percentage points but remained below that of the explicit model with one water node per protein residue.

We examined the local water-count distribution to assess whether the initial latent capacity was necessary. Across PDBbind-WM, PoseBusters-WM and Astex-WM, 108,326, 1,139 and 234 ligand anchors, respectively, had at least one assigned WaterMap site. Of these anchors, 49.93%, 58.12% and 59.83% carried one water, and 77.73%, 84.46% and 83.76% carried one or two, respectively (Figure 1b). Reducing the latent vector from 16 to 4 dimensions maintained joint oracle success at 77.27% and yielded an RMSD-only oracle success rate of 86.36% (Table 1, row 6). The larger latent representation therefore offered no additional docking benefit in these experiments.

Because reducing the latent dimensionality left joint docking success unchanged, we next examined what information the compact representation retained. We evaluated how well the four-dimensional VAE reconstructed water states on 3,907 valid ligand anchors from 428 PoseBusters complexes. As shown in Table 2, posterior-mean reconstruction accuracy decreased as the number of waters per anchor increased. Exact water-count accuracy was 100.00% for anchors with one water and 6.15% for those with at least three waters. For single-water anchors, forward and reverse linear fits gave *μ_v_ ≈−*2.2766 *Δ r, Δ r≈−* 0.4286 *μ_v_*, where *μ_v_* is the vector posterior mean and *Δ r* is the water oxygen displacement relative to its ligand anchor. The corresponding test R² values were 0.9778 and 0.9777, respectively. These findings suggest that the predominance of single-water cases favored a linear coordinate shortcut: the VAE largely rescaled single-water offsets into its latent vector, while retaining less of the independent geometry of multiple waters.

**Table 2.** Reconstruction and coordinate recovery with the four-dimensional water VAE.

| **Reference waters** | **Anchors** | **Water-matching F1** | **Offset RMSD (Å)** | **Exact count accuracy (%)** | **Linear coordinate recovery R²** |
|---|---|---|---|---|---|
| 0 | 2,532 | N/A | N/A | 99.96 | N/A |
| 1 | 1,000 | 1.0000 | 0.2853 | 100.00 | 0.9777 |
| 2 | 310 | 0.9692 | 0.5105 | 98.06 | 0.2104 |
| ≥3 | 65 | 0.6821 | 1.5686 | 6.15 | 0.0686 |

Reconstruction uses the posterior mean obtained by encoding reference waters. Matching F1 uses an anchor-local 1.2 Å threshold after occupancy filtering and NMS. Offset RMSD uses fixed correspondence for occupied reference slots, without rigid alignment. Water-count accuracy is calculated before NMS. The reverse linear probe maps vector posterior means to reference offsets, with fitting and test splits separated by complex. Independent probe test sets contain 229, 67 and 11 anchors for the one-, two- and ≥3-water groups, respectively; these differ from the full reconstruction groups. N/A, not applicable.

Based on these findings, we removed the VAE and directly embedded each slot’s occupancy and coordinate offset in the features of its carrier. With three slots per ligand polar atom, this model achieved 87.01% RMSD-only oracle success and 80.2% joint oracle success, an increase of 2.93 percentage points in joint success over the 16-dimensional VAE model (Table 1, row 6 and 7). This direct encoding retains a separate coordinate representation for each water slot and eliminates the additional VAE pretraining and reconstruction stages.

Guided by the results of the residue-anchored explicit water model, we changed the carriers from ligand polar atoms to protein Cα atoms while retaining three slots per carrier. RMSD-only and joint oracle success increased to 88.31% and 81.2%, respectively. To assess how the number of water slots affects docking accuracy, we increased the capacity from three to six slots per residue. The corresponding success rates rose to 89.61% and 83.77% (Table 1, row 8 and 9). This six-slot model retained 94.74%, 95.81% and 96.01% of the assigned reference waters in PDBbind-WM, PoseBusters-WM and Astex-WM, respectively (Figure 1b). Based on its docking performance and local water coverage, we selected this six-slot, residue-associated representation for HydratedDock.

### Architecture and workflow of hydrated docking

These investigations addressed the three challenges and guided the design of HydratedDock’s architecture and workflow. HydratedDock extends SigmaDock with a water encoder and decoder while retaining its fragment-based ligand representation (Figure 2a,b). The protein coordinates remain fixed. The ligand is partitioned at rotatable bonds into rigid fragments, each described by a translation and rotation, and protein residues carry six candidate water slots. Molecular encoders extract protein and ligand features, and the water encoder maps slot occupancies and offsets into scalar and vector channels. A shared EquiformerV2 interaction network combines these features with edge attributes and diffusion-time conditioning.^30^

**Figure 2.**
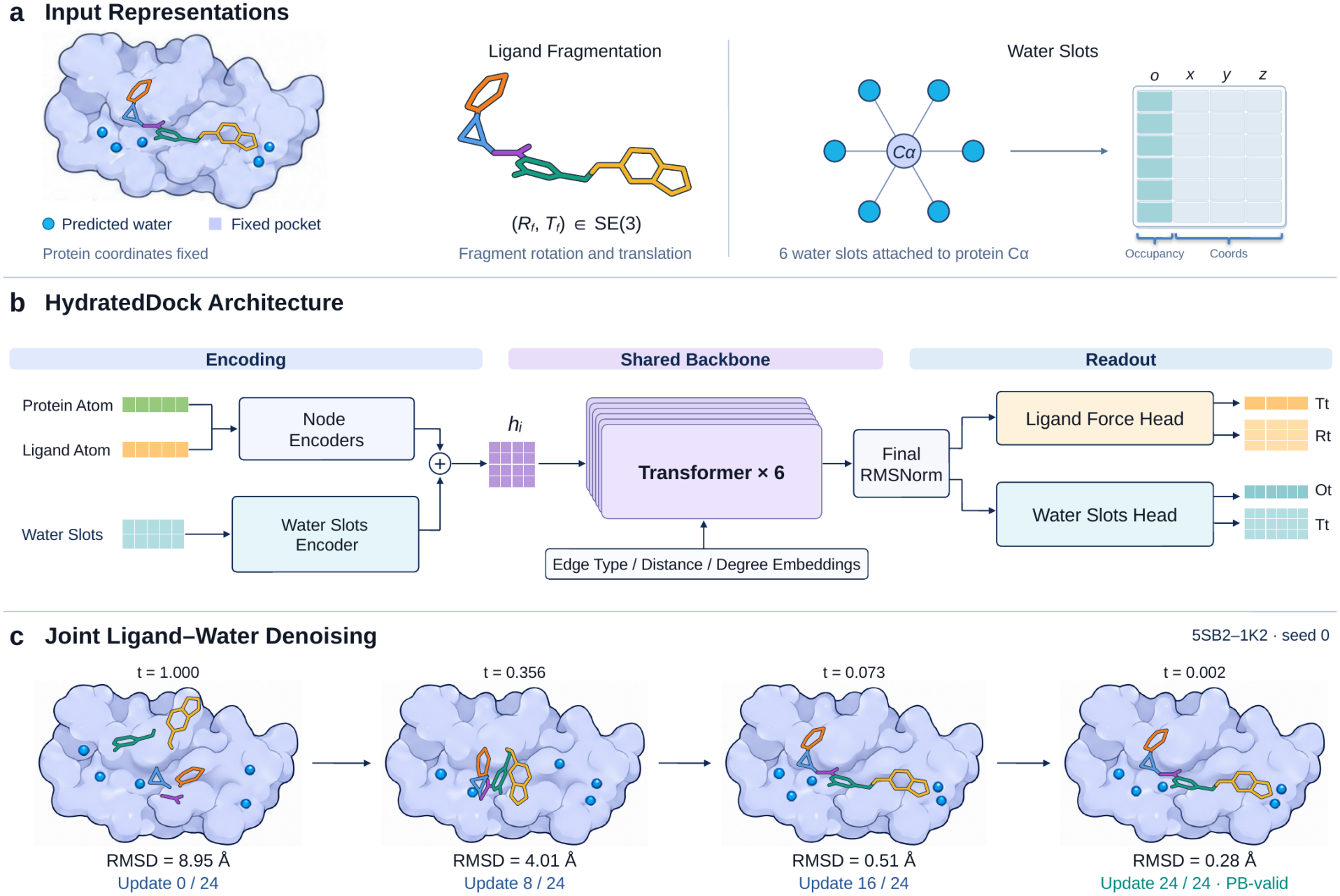
HydratedDock representation, architecture and generation workflow. (a) The protein structure is fixed, the ligand is divided into rigid fragments at rotatable bonds, and six water slots are attached to each eligible protein residue Cα carrier. Each slot contains an occupancy component and three coordinate components. (b) Molecular node encoders and a water-slot encoder supply features to a shared EquiformerV2 interaction network. Two readout branches predict ligand-fragment translation and rotation and water-slot occupancy and translation. The water encoder, water decoder and integration of water features into shared message passing extend the SigmaDock architecture. (c) Joint denoising for the 5SB2 complex. At t = 1, ligand fragments and water states are randomized. The ligand fragments assemble into the bound pose as the water configuration is refined. The displayed ligand RMSD decreases from 8.95 Å to 0.28 Å over 24 updates, and the final pose passes PoseBusters checks.

Two output branches read the shared representation. The ligand branch predicts atom-level pseudoforces that determine fragment translation and rotation, while the water branch predicts updates to slot occupancies and coordinate offsets. Joint message passing allows the current ligand poses and hydration sites to affect both updates at every denoising step. Water coordinates are represented within the existing residue features, so this formulation does not require separate water nodes or a VAE. The decoder still returns individual water oxygen coordinates and occupancy scores.

Generation begins with randomized ligand fragments and water states. As denoising proceeds, the fragments assemble into a ligand pose and the water states localize around the pocket (Figure 2c). The 5SB2 example illustrates this coupled process: initially dispersed fragments progressively recover the bound ligand geometry while the local water configuration is updated within the same trajectory. After generation, the inherited SigmaDock scoring pipeline selects ligand candidates, and the hydration-site procedure described below combines water predictions across independent samples.

### Docking performance across benchmarks and sequence-similarity groups

We first compared HydratedDock and SigmaDock on PB308 as the sampling budget increased from one to 40 candidates (Figure 3a,b). Top-1 denotes the pose selected by the scoring pipeline implemented in SigmaDock, whereas the oracle counts a complex when at least one candidate satisfies the evaluation criterion. Both models benefited from additional sampling. At a budget of 40 candidates, RMSD-only Top-1 success reached 85.1% for HydratedDock and 81.2% for SigmaDock. Requiring the same pose to pass PoseBusters checks gave joint Top-1 success rates of 84.1% and 79.2%, respectively. HydratedDock therefore improved pose recovery by 3.9 percentage points and joint success by 4.9 percentage points under the same candidate budget and ranking procedure.

**Figure 3.**
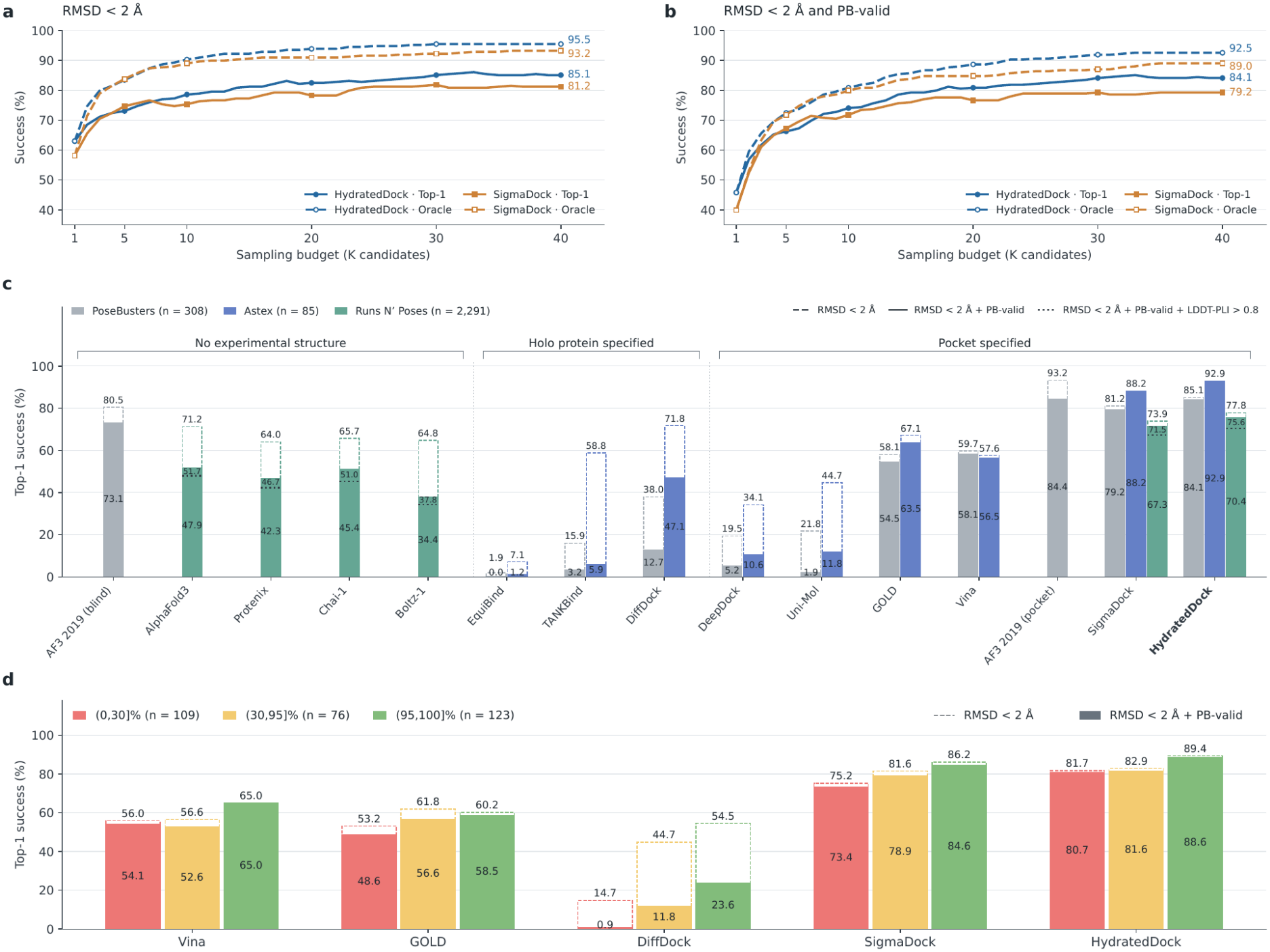
Ligand docking performance. (a,b) Top-1 and oracle docking success rates at different sampling budgets on PoseBusters (n = 308), evaluated using (a) RMSD < 2 Å and (b) RMSD < 2 Å together with PoseBusters validity. Top-1 predictions are selected using the common SigmaDock ranking pipeline; oracle success requires at least one candidate in the sampled pool to satisfy the evaluation criteria. (c) Top-1 performance on PoseBusters (n = 308), Astex (n = 85) and Runs N’ Poses (n = 2,291). Outlines and fills distinguish RMSD-only success, joint RMSD/PoseBusters success, and joint success with the additional lDDT-PLI > 0.8 criterion. Methods are grouped according to the input provided: no experimental structure, a supplied holo protein, or a supplied pocket. HydratedDock and SigmaDock were evaluated in this study; results for the other methods are taken from the corresponding publications. (d) Docking performance on PoseBusters subsets grouped by sequence similarity: (0, 30]%, (30, 95]% and (95, 100]%, comprising 109, 76 and 123 complexes, respectively. Dashed outlines indicate RMSD-only success, and solid fills indicate joint RMSD/PoseBusters success. Results for comparator methods other than HydratedDock and SigmaDock are taken from published evaluations.

The oracle results also improved with hydrated generation. At 40 candidates, HydratedDock achieved 95.5% RMSD-only and 92.5% joint oracle success, compared with 93.2% and 89.0% for SigmaDock. Both methods generated successful candidates that their scoring pipeline did not rank first. For HydratedDock, the gap between joint oracle and Top-1 success was 8.4 percentage points, identifying pose selection as a remaining source of lost accuracy.

The advantage over SigmaDock extended to Astex and Runs N’ Poses (Figure 3c).^28,31^ On the 85-complex Astex set, HydratedDock reached 92.9% for both RMSD-only and joint Top-1 success, compared with 88.2% for SigmaDock. On the 2,291-complex Runs N’ Poses set, RMSD-only success increased from 73.9% to 77.8%, and joint success increased from 71.5% to 75.6%. With the additional criterion of lDDT for protein-ligand interactions (lDDT-PLI) > 0.8, the rates were 67.3% and 70.4%, respectively.

We further evaluated sequence-similarity groups within PB308 (Figure 3d). HydratedDock achieved RMSD-only Top-1 success rates of 81.7%, 82.9% and 89.4% in the (0, 30]%, (30, 95]% and (95, 100]% groups, respectively. The corresponding SigmaDock values were 75.2%, 81.6% and 86.2%. HydratedDock also had the highest joint success among the five methods shown in each group, reaching 80.7%, 81.6% and 88.6%. Among the three AI docking methods in this comparison, its RMSD-only success varied least across the sequence-similarity groups. The improvements therefore extended to the lowest-similarity subset, which contained 109 complexes. Together, these results demonstrate that incorporating solvent effects through hydrated docking improves docking accuracy and generalization.

### Hydration-site recovery from joint ligand-water predictions

We compared HydratedDock with SuperWater against a shared set of WaterMap reference sites on PB308. Both use equivariant generative models for water coordinates, while HydratedDock updates ligand and water states together. To extend the standard scoring and clustering workflow, we developed an aggregation procedure to combine these joint predictions into one set of hydration sites (Figure 4a). Its parameters were initialized empirically and tuned on Astex before application to PB308.

**Figure 4.**
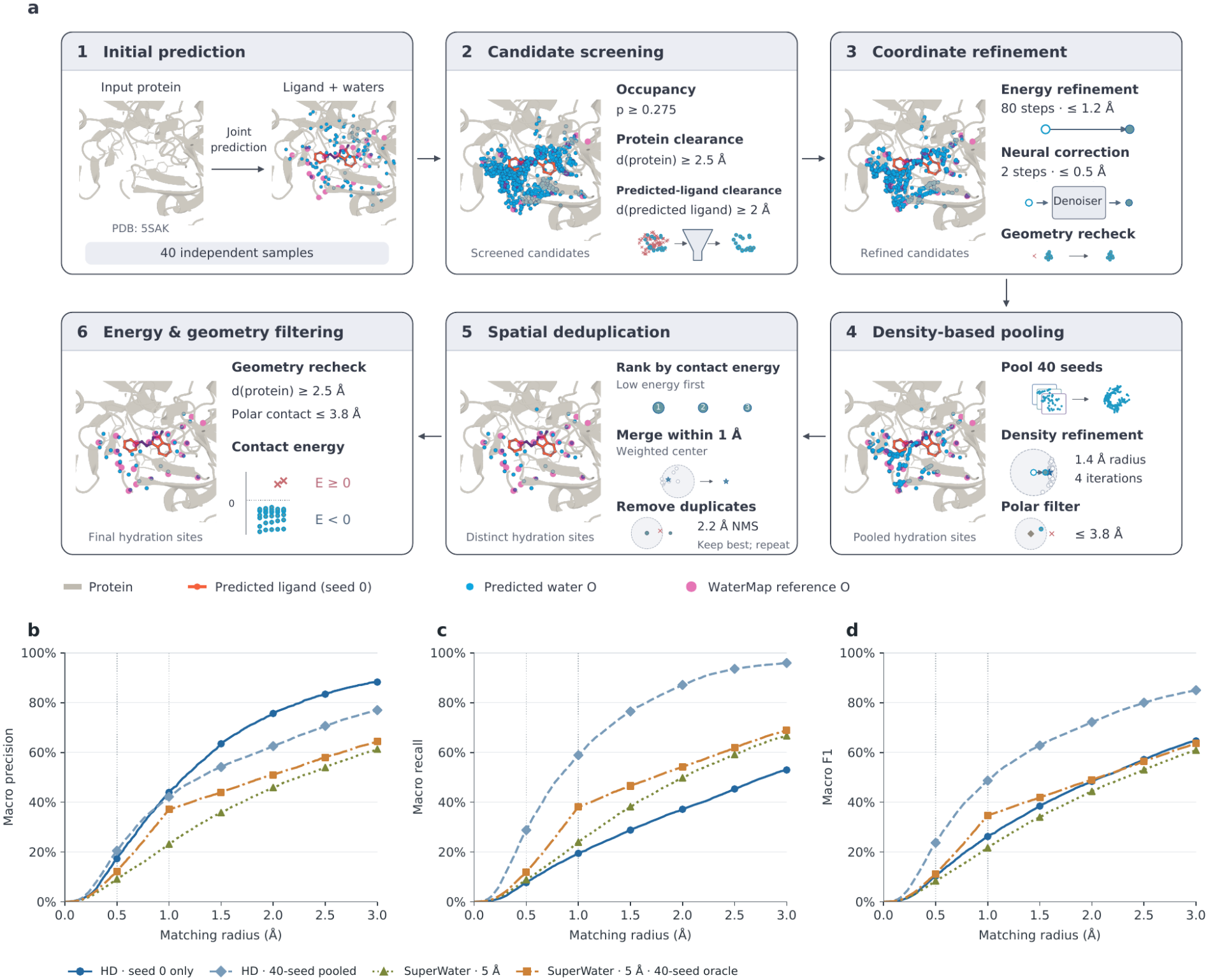
Hydration-site aggregation and prediction performance. (a) Aggregation workflow illustrated for the 5SAK-ZRY complex: joint prediction, candidate screening, coordinate refinement, density pooling, spatial deduplication, and energy and geometry filtering. Parameters were initialized empirically and tuned on Astex (n = 85). Water predictions from 40 HydratedDock samples are pooled to obtain a single set of hydration-site oxygen coordinates. The protein is shown in warm gray, the ligand predicted with seed 0 in coral, predicted water oxygens in cyan, and the 24 WaterMap reference oxygens in translucent magenta. (b–d) Averaged precision, recall and F1 scores as a function of the oxygen matching radius on PoseBusters (n = 308), evaluated against 9,079 shared WaterMap reference sites.

For each complex, HydratedDock generates ligand poses, water coordinates and occupancies in 40 independent sampling runs. Candidate screening removes low-occupancy waters and waters that clash with the protein or predicted ligand. The retained coordinates undergo a physical refinement using a protein-water contact potential over protein heavy atoms within 8 Å. We then pass the physically refined water coordinates back through the trained HydratedDock model for two coordinate updates at the fixed diffusion time t = 0.04, keeping protein and ligand coordinates and water occupancies fixed. At each update, the current water coordinates are moved halfway toward the denoised positions predicted by the model. The corrected candidates are pooled across samples, moved toward local density centers, and filtered to retain polar contacts within 3.8 Å. Candidates are then ranked by protein contact energy, neighbors within 1 Å are merged, and non-maximum suppression (NMS) removes redundant centers. Final energy and geometry checks yield one set of hydration-site oxygen coordinates.

HydratedDock had higher averaged F1 scores than SuperWater at the corresponding sampling budgets (Figure 4b-d). At a 1 Å matching radius, single-sample HydratedDock reached 26.22%, compared with 21.71% for single-sample SuperWater. Pooling HydratedDock samples increased F1 to 48.70%, whereas the 40-sample SuperWater oracle reached 34.76%. Aggregation improved HydratedDock F1 by 22.48 percentage points over its single-sample result and by 13.95 percentage points over the SuperWater oracle. It should be noted that HydratedDock’s 40-sample result is obtained by aggregating predictions without using reference water positions and is therefore not an oracle result. By contrast, SuperWater’s 40-sample oracle uses the reference sites to select the sample with the highest F1 at 1 Å for each complex and retains that sample throughout the radius scan. Despite this oracle advantage, SuperWater’s F1 remains below that of HydratedDock’s aggregated prediction.

The averaged precision and recall curves show how aggregation changes water-site recovery. At 1 Å, single-sample HydratedDock had a precision of 43.95%, compared with 23.19% for single-sample SuperWater and 37.11% for its oracle. Pooling changed HydratedDock precision to 42.21% and increased recall from 19.46% to 58.91%. The pooled output had the highest F1 curve over the scanned radii, consistent with complementary water-site information across joint predictions.

### Virtual screening with HydratedDock

We assessed whether the generated poses support early enrichment in virtual screening. The gap between oracle and Top-1 docking performance motivated combining HydratedDock and SigmaDock with RTMScore, which scores protein-ligand complexes using a learned residue-atom distance likelihood potential and is good at selecting native-like binding poses and enriching active compounds in virtual screening.^32^ On the 81-target DEKOIS 2.0 benchmark,^33^ both combinations achieved an averaged BEDROC of 0.5342 at α = 80.5, the highest reported mean among the nine workflows compared (Figure 5a). HydratedDock + RTMScore ranked first on 26 targets, compared with 18 for SigmaDock + RTMScore (Figure 5b). The two methods had the same mean at four decimal places, while HydratedDock ranked first on more targets.

**Figure 5.**
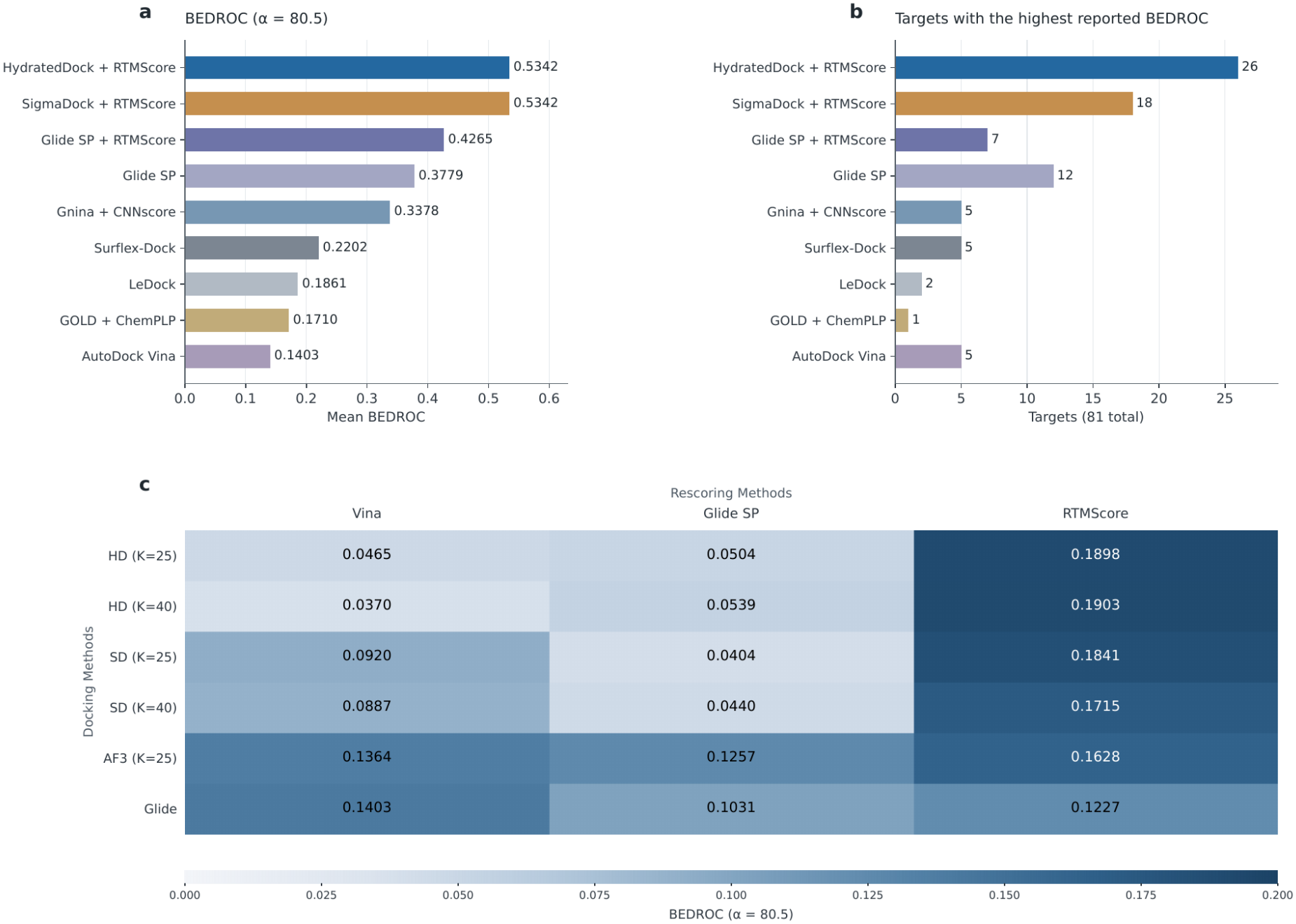
Virtual screening performance. (a) Averaged BEDROC (α = 80.5) across 81 DEKOIS 2.0 targets for nine docking and scoring workflows. Each target has equal weight, and larger values indicate better early enrichment. (b) Numbers of targets on which each workflow achieves the highest reported BEDROC. (c) BEDROC values for an LTK library of 4,608 compounds, including 338 actives defined by >50% inhibition at 10 μM. Rows specify pose sources and candidate budgets K; columns specify Vina, Glide SP and RTMScore rescoring. Each scorer independently selects its best-scoring pose per compound and then ranks the complete library. HD, HydratedDock; SD, SigmaDock; AF3, AlphaFold 3.

We next evaluated an internal LTK library containing 4,608 compounds with previously measured inhibition data. Of these compounds, 338 were active under the criterion of >50% inhibition at 10 μM. We combined three docking/co-folding methods (HydratedDock, SigmaDock and AlphaFold 3) with three scoring functions: AutoDock Vina, Glide standard precision (SP) and RTMScore. Each scoring function independently selected its best-scoring candidate for each compound before ranking the library. As shown in Figure 5c, the preferred scoring function depended on the docking/co-folding methods: RTMScore gave the best results for HydratedDock, SigmaDock and AlphaFold 3, whereas Vina performed best on the Glide poses. Besides, HydratedDock with 40 candidates and RTMScore gave the highest BEDROC among the tested combinations, 0.1903; using 25 candidates gave 0.1898. The corresponding SigmaDock values were 0.1715 and 0.1841. These results demonstrate that accounting for solvent effects during docking can improve virtual-screening performance.

## Conclusion

In this study, we explored different paradigms to address three key challenges in modeling protein–ligand–water interactions with deep learning. These investigations led to the development of HydratedDock, which jointly generates ligand binding poses and local hydration states in a fixed protein pocket. A common WaterMap workflow constructs high-quality protein-ligand-water datasets which supply consistent simulation-derived targets, and residue-associated, side-chain-like water slots define a candidate-water space that can be constructed in the same way during training and inference. The representation experiments favor direct occupancy and coordinate representation over the tested VAE alternatives, with six slots per residue balancing local water coverage and docking performance. Shared equivariant denoising improves pose recovery and physical validity over SigmaDock on PB308, Astex and Runs N’ Poses. Combining independent water predictions with coordinate refinement and density pooling further improves hydration-site recovery. In virtual screening, HydratedDock and SigmaDock have the same reported mean BEDROC on DEKOIS 2.0, but HydratedDock wins more targets and gives the highest early enrichment among the tested LTK workflows. The remaining gap between generated and selected docking poses points to pose ranking as a direct opportunity for further improvement.

## Methods

### Datasets and WaterMap hydration targets

The training collection contains 19,443 protein-ligand complexes from PDBbind2020, with waters generated by WaterMap as hydration targets.^26^ We evaluate docking on PB308 (308 complexes), Astex (85 complexes) and the 2,291-complex Runs N’ Poses set used in Figure 3.^27,28,31^ PDBbind-WM, PoseBusters-WM and Astex-WM denote the WaterMap-processed datasets and are used for hydration-site learning and prediction.

WaterMap calculations use Schrödinger Suite 2025-3. Each protein structure and its bound ligand are merged and prepared jointly with Protein Preparation Wizard, with Epik processing and restrained minimization disabled (-noepik and -noimpref). The prepared complex is separated into receptor and ligand components for WaterMap input generation. The ligand is retained throughout the calculation, and hydration is analyzed within 10 Å of the ligand. Preparation errors arising from incorrect bond connectivity or hydrogen assignments are corrected before rerunning the same protocol, preserving the coordinates of existing protein and ligand heavy atoms.

Systems use the optimized potentials for liquid simulations (OPLS) force field specified as S-OPLS and the four-point transferable intermolecular potential (TIP4P) water model in an orthorhombic box with a 10 Å solvent buffer. Equilibration includes 100 ps of restrained Brownian dynamics and successive 12 ps Langevin stages in the canonical (NVT) and isothermal-isobaric (NPT) ensembles at 10 K, followed by 60 ps of NPT equilibration. A 1 ns grand canonical Monte Carlo (GCMC) stage at 300 K solvates the pocket, followed by a further 120 ps of NPT equilibration. Production simulations run for 2 ns in the NPT ensemble at 300 K, retaining positional restraints on non-solvent heavy atoms.

WaterMap clusters the sampled water positions into hydration sites with a 1 Å site radius, then performs test-particle insertion, hydrogen-bond analysis and thermodynamic post-processing. Calculations are accepted after successful workflow completion and generation of a readable final Maestro file. Receptor, ligand and hydration-site structures are exported as separate Protein Data Bank (PDB) files in a common coordinate frame. Each hydration site is written as a single HOH oxygen atom, and all sites are exported without an energy cutoff. These oxygen coordinates define the WaterMap reference sites used for hydration modeling.

For residue-based water assignment, the pocket contains complete residues within 5 Å of ligand heavy atoms. Each reference water is assigned uniquely to its nearest eligible protein polar atom within 3.8 Å and then associated with that atom’s residue Cα. Within each carrier, sites are ordered by anchor distance, and the nearest six are retained. The slot capacity is fixed before inference, while occupancy is predicted. The broader coverage analysis in Figure 1a counts all waters within 10 Å of ligand heavy atoms before carrier assignment or capacity truncation.

### Model architecture

HydratedDock extends SigmaDock^10^ to jointly generate ligand binding poses and local hydration sites in a fixed protein pocket. It retains the molecular graph, protein and ligand encoders, and fragment-based SE(3) diffusion framework, in which each ligand fragment is described by a rotation *R_f_ ∈ SO* (3) and a translation *T_f_ ∈ R*^3^. A water encoder and decoder couple hydration-site prediction to ligand generation (Figure 2a,b).

Local waters are represented as optional, side-chain-like components of protein residues. Each eligible Cα carrier has *K* = 6 ordered water slots, each storing an occupancy and a coordinate offset. Reference waters are assigned and ordered as described above.

For the Cα carrier *i* at *c_i_*, let *b_ik_ ∈*{0,1} indicate whether slot *k* is occupied and let *y_ik_* denote the reference water-oxygen position. The signed occupancy and scaled coordinate offset are concatenated across slots to form the residue-level water representation:

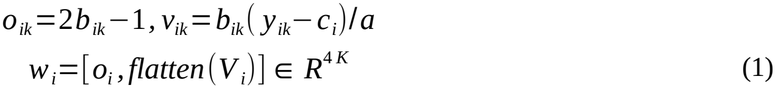

Here *a* = 2.7 Å, *o_i_* is the row vector of six signed occupancies, and *V _i_* contains the corresponding three-dimensional offsets as rows. Together, they form a 24-dimensional vector per residue. Empty slots have a signed occupancy of −1 and a zero offset. Training and inference use the same carriers and slot capacity. Reference occupancies and offsets are perturbed during training, whereas all 24 components are initialized from standard Gaussian noise at inference.

At diffusion time *t*, the water encoder receives the perturbed occupancies and offsets in *w_i,t_*. Occupancies are invariant under rotation, whereas offsets transform as vectors. Learned projections map these components to the *l*=0 and *l*=1 channels of the Cα carrier and add them to the corresponding scalar and vector features, *h_i_*^(0)^ and *h_i_*^(1)^:

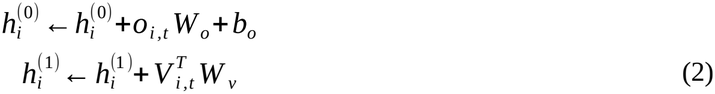

Here *o_i,t_* and *V _i,t_* denote the perturbed occupancies and offsets. The learned matrices *W_o_* and *W _v_* project the six slots into 128 feature channels, and *b_o_* is the scalar-channel bias. Each slot has distinct projection coefficients. The vector projection shares its weights across spatial components and has no bias, preserving rotational equivariance.

At each denoising step, the encoded water features are combined with protein and ligand features in the shared EquiformerV2 network^30^, conditioned on diffusion time and molecular edge attributes. Water features are refreshed as occupancies and offsets change, and protein-ligand spatial edges are updated with the ligand geometry. Through shared message passing, the current hydration sites inform ligand motion, while the current ligand pose informs water predictions.

The ligand branch uses SigmaDock’s atom-level pseudoforces to determine fragment translation and rotation. The water decoder applies equivariant graph attention to the shared features and produces one invariant scalar and one equivariant three-dimensional vector per slot. Scaling these outputs by the inverse conditional standard deviation gives the diffusion score for water occupancies and offsets, *s_θ_^W^*.

### Joint diffusion and training

The training objective combines SigmaDock’s fragment-diffusion losses^10^ with supervision of water occupancies and coordinate offsets. A diffusion time is sampled uniformly for each complex and shared by the ligand and water perturbations. The ligand terms retain the translation and rotation score-matching losses:

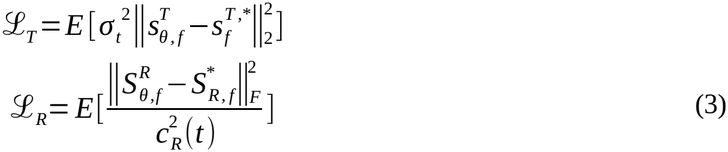

Starred quantities denote conditional score targets, and the remaining scores are model predictions. The conditional standard deviation *σ _t_* scales the translation loss, while *c _R_*(*t*) is the root-mean-square rotational score per spatial component. Fragment translations in the normalized pocket frame and water occupancies and offsets follow the same variance-preserving noise schedule; fragment rotations undergo isotropic diffusion on *SO* (3)^34^.

The water losses supervise occupancy in every labeled slot and coordinate offsets only in occupied slots. Unlabeled carriers are excluded. For an error vector *u*, a component mask *m* selects the supervised entries, defining the masked mean squared norm:

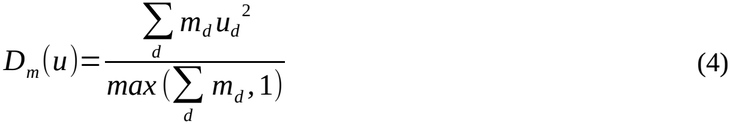

Let *w*_0_ and *w_t_* contain the reference and perturbed water occupancies and offsets, respectively. The perturbation distribution is Gaussian with conditional mean *α_t_ w*_0_ and isotropic standard deviation *σ _t_*, where *α_t_* is the signal attenuation factor. Using the predicted water score *s_θ_^W^*, we estimate the reference occupancies and offsets and define the score-matching and reconstruction losses as

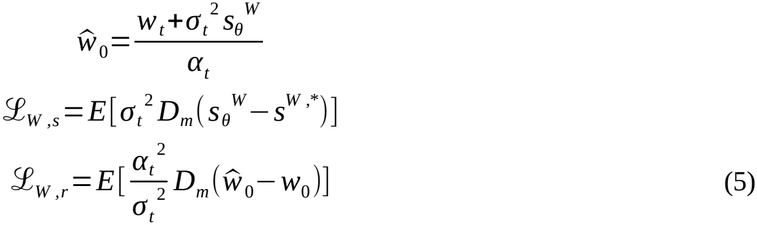

With the mask and time-dependent weights in Eqs. (4) and (5), the two water losses are algebraically equivalent. Both enter the joint training objective with the same weight:

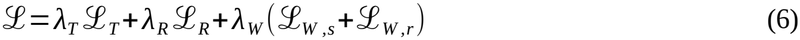

The coefficients *λ_T_, λ_R_, λ_W_* weight the translation, rotation and water losses, respectively. Within each complex, ligand losses are averaged over fragments and water losses over labeled residue carriers; these losses are then averaged across complexes. All network components are trained jointly with random rotations of molecular coordinates and random ligand fragmentation.

HydratedDock was trained for 512 epochs following the SigmaDock training configuration, without a separate validation split.^10^ Evaluation used the checkpoint from the final epoch (epoch index 511). The optimizer settings, learning rate, batch size, diffusion schedules, loss weights and sampling parameters are specified in the configuration files to be released with the code.

### Joint generation and scoring

Joint generation follows SigmaDock’s ligand-fragment initialization and nonuniform sampling time grid^10^. With the protein fixed, Euler updates jointly advance fragment poses, water occupancies and coordinate offsets, while the reverse-noise magnitude decreases along the trajectory.

After denoising, water oxygen coordinates are recovered as *ŷ_ik_* =*c_i_* +*a v̂_ik_*. A sigmoid converts each signed occupancy estimate to an occupancy score. Slots satisfying *sigmoid* (*ô _ik_*)*≥ τ_occ_* are retained at *τ _occ_*=0.5, equivalently *ô _ik_ ≥* 0. Sampling with independent random seeds generates a candidate pool for each complex.

Ligand candidates are ranked using Vinardo affinity and a geometric consistency factor. Vinardo is evaluated in GNINA’s score-only mode. For each pose, *q* is the fraction of passed checks for bond lengths, bond angles, tetrahedral chirality, internal steric clashes and minimum distance to the protein. The ranking score is^35,36^

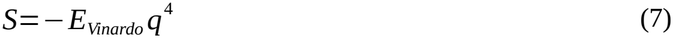

Here *E_Vinardo_* denotes the Vinardo affinity. Candidates are ranked in descending order of *S*. HydratedDock and SigmaDock use the same sampling budget and ranking procedure.

### Hydration-site aggregation pipline

Post-processing parameters were initialized empirically. Occupancy, spatial-filtering and coordinate-refinement settings were then tuned on the 85-complex Astex set using averaged F1 at a 1 Å matching radius and held fixed for PB308. Initial screening retains candidates with an occupancy score of at least 0.275, a minimum distance of 2.5 Å to protein heavy atoms and a minimum distance of 2.0 Å to the predicted ligand from the same sample. The aggregation cutoff is applied directly to the full candidate arrays, independently of the basic decoder’s 0.5 occupancy mask.

For physical refinement, each retained oxygen is assigned its 256 nearest protein heavy atoms, or all atoms if fewer are present. This neighbor list remains fixed during refinement, and only interactions within 8 Å contribute. The contact potential uses the Gaussian attraction, steric-repulsion and hydrogen-bond terms of Vina, with a directional factor for donor N-H contacts. ^37^ For surface separation g = d − r − 1.7 Å, where d is the oxygen-atom distance and r is the protein atom’s contact radius, the pair energy is u(g) = −a exp[−(g/b)^2^] − c exp[−((g − μ)/s)^2^] + q min(g, 0)^2^ − hχA clip(−g/δ, 0, 1). The coefficients a, b, c, μ, s, q, h and δ and the element-specific radii are specified in the implementation to be released with the code. The indicator χ identifies compatible polar atoms, and clip limits its argument to [0, 1]. For donor N-H groups, A is the squared positive cosine between the N-to-H and H-to-water directions, using the best-aligned hydrogen; A = 1 for other compatible polar contacts.

The refinement objective sums these pair energies and adds the harmonic restraint (κ/2)||x − x₀||², where x₀ is the starting oxygen coordinate and κ = 0.05. We use 80 gradient-descent updates with a nominal step size of 0.1. Each update is capped at 0.05 Å, and the resulting coordinate is projected onto the ball of radius 1.2 Å centered on the starting coordinate. The 1.2 Å limit therefore bounds the cumulative physical displacement. The contact energy used for subsequent ranking and filtering excludes the restraint term.

The physically refined waters are then passed through the trained denoiser for two coordinate updates at the fixed diffusion time t = 0.04. At each update, the water coordinates move halfway toward the denoised positions predicted by the model. Protein and ligand coordinates and water occupancies remain fixed. After each update, the water displacement is clipped to a maximum of 0.5 Å relative to the physically refined position. Protein and sample-specific predicted-ligand clearance are checked again after these updates.

Corrected candidates are pooled across samples. Density refinement uses an occupancy-weighted Gaussian kernel with a 1.4 Å bandwidth and neighborhood radius. In each of four iterations, a candidate moves 75% of the way toward its local weighted center; the coordinates defining the candidate density remain fixed. Waters without a protein polar atom within 3.8 Å are removed. Candidates are ranked by protein contact energy, neighbors within 1 Å are merged into weighted centers, and NMS with a 2.2 Å separation removes duplicate sites. Final centers are checked for protein clearance and polar contacts, and those with non-negative contact energy are discarded. Single-sample output also retains the predicted-ligand clearance check; pooled output is filtered against the protein environment.

### Ligand docking evaluation

Ligand pose accuracy is measured by symmetry-corrected heavy-atom RMSD to the bound reference pose in the complex coordinate frame. The primary benchmark criterion is RMSD < 2 Å. Physical validity requires all checks in the complete PoseBusters redocking protocol to pass, including chemical consistency, intramolecular geometry and energy, and intermolecular compatibility.^27^ Joint success requires the same candidate to satisfy both criteria.

For the main comparisons in Figure 3, HydratedDock and SigmaDock use the same candidate budget and Vinardo-based ranking procedure. At each budget, Top-1 evaluates the highest-ranked pose and oracle coverage evaluates whether any candidate in the pool succeeds. The largest budget is 40 independently seeded candidates, with one pose per sampling request. Each complex contributes once to each rate. Runs N’ Poses also reports the conjunction of RMSD < 2 Å, PoseBusters validity and lDDT-PLI > 0.8. The sequence-similarity analysis uses the three groups and sample counts shown in Figure 3d.

The representation comparisons in Table 1 use ten candidates per PB308 complex and report candidate-pool oracle rates. Joint oracle success requires one candidate to pass both the RMSD criterion and PoseBusters checks. The models with direct embedding of water occupancies and coordinate offsets use weights after 512 training epochs (epoch index 511) and outer sampling seed 0.

### VAE reconstruction and coordinate-recovery diagnostics

The four-dimensional VAE diagnostic uses posterior-mean reconstructions of the reference waters for 3,907 ligand anchors in 428 complexes. The latent state consists of one scalar and one three-dimensional vector, and the input contains up to five water slots.

A reverse linear probe maps the vector posterior mean to reference water offsets, with fitting and testing separated by complex. The independent test sets contain 229 single-water anchors, 67 two-water anchors and 11 anchors with at least three waters.

### Hydration-site evaluation

All four hydration curves use the same 9,079 WaterMap reference oxygen positions across PB308. These references lie within 10 Å of the bound ligand and follow the residue-assignment rule described above: assignment to the nearest eligible protein polar atom within 3.8 Å in the supplied pocket, with at most six sites per residue. The 24 reference oxygens shown for 5SAK-ZRY in Figure 4a come from this same set.

Precision and recall use independent nearest-neighbor queries in the two directions. A predicted oxygen is a hit if any reference water-oxygen lies within the matching radius; a reference water-oxygen is covered if any prediction lies within that radius. Multiple sites may share a nearest neighbor. For each complex, precision is the fraction of predictions that are hits, recall is the fraction of references covered, and F1 is their harmonic mean. Each metric is then averaged across all 308 complexes. Empty predictions contribute zero to all three metrics and remain in the average. The matching radius is scanned from 0 to 3 Å in 0.01 Å increments, with prediction coordinates fixed throughout.

HydratedDock is evaluated using seed 0 alone and by pooling all available independently seeded predictions. The pool contains 40 samples per complex except 7ZXV-45D; all 308 complexes remain in the evaluation. To ensure a fair comparison using the same ground-truth hydration sites as HydratedDock, we retrained SuperWater with its protein-pocket radius reduced from the original 15 Å to 5 Å, keeping all other parameters unchanged. We used an Astex-selected confidence cutoff of 0.05. Its scoring and clustering procedure is applied separately to each sample. The 40-sample oracle selects the seed with the highest F1 at 1 Å for each complex, resolving ties by the smallest seed index, and keeps that seed fixed across the radius scan. The pooled HydratedDock output is formed without reference-based sample selection.

### Virtual screening evaluation

Virtual screening performance is measured by BEDROC with α = 80.5.^38^ For DEKOIS 2.0, BEDROC is computed separately for each of the 81 targets and then averaged with equal target weights. The target-win analysis counts unique first places among the nine compared workflows (Figure 5b). HydratedDock and SigmaDock poses are scored with RTMScore for the principal comparisons.

The LTK evaluation uses 4,608 previously tested compounds, with activity defined as inhibition >50% at 10 μM, yielding 338 actives. Pose-source settings are HydratedDock and SigmaDock with K = 25 or 40, AlphaFold 3 with K = 25, and Glide. Vina, Glide SP and RTMScore are applied independently to each candidate collection.^32,37,39^ Each scorer selects the best-scoring pose for each compound according to its own score direction, after which the full compound library is ranked and BEDROC is calculated.

## Data and code availability

The processed HydratedDock datasets are deposited on Zenodo at https://zenodo.org/records/25051653. The original PoseBusters and Astex datasets are available at https://zenodo.org/records/8278563. The source code, training and sampling configurations, and evaluation scripts will be made available at https://github.com/schrojunzhang/HydratedDock_Official.

## Author contributions

Xujun Zhang conceived the research idea, led the overall project, and designed the initial model architecture. Yiyang Shen explored the implicit modeling approach, developed the code, designed the experiments, and wrote the Methods section. Saibin Yang explored the explicit modeling approach and contributed to code development and experimental design. Tingjun Hou, Chao Shen and Mengcen Wang contributed to the conceptual development, provided foundational resources, and offered strategic guidance throughout the research. Jiale Zheng and Shi Li conducted the virtual screening experiments. Zichang Jin, Shukai Gu, Peichen Pan and Jike Wang performed the computations for the docking and hydration-site prediction experiments and contributed to discussions of the results.

